# Over-representation of functional genomic regions in runs of homozygosity

**DOI:** 10.64898/2026.12.14.773983

**Authors:** Rebecca S. Taylor, Micheline Manseau, Sonesinh Keobouasone, John L. Ringrose, Lisa-Marie Leclerc, Mary Gamberg, Vicki Trim, Paul J. Wilson

## Abstract

Genomic measures of inbreeding are increasingly being used as vulnerability indicators for wildlife populations. However, the study of how inbreeding impacts fitness is an emerging field, and it is unknown how functional vs neutral portions of the genome are affected. We used 84 whole genome sequences from Arctic and barren-ground caribou populations presenting different demographic histories to investigate if functional regions are more enriched in runs of homozygosity (ROH). We used two approaches to identify both putatively functional and deleterious variants for each population and measured whether ROH were non-randomly distributed across the genome with respect to these genic regions. We found that levels of inbreeding varied across the caribou populations studied reflecting their different histories. We also found that as inbreeding increases, so does the proportion of the functional regions in ROH when compared to overall genome-wide ROH, apart from some categories of putatively deleterious variation. Similarly, we found that the density of genes is higher within ROH aside from those with putatively strongly deleterious variants. These patterns could be due to the retention of ROH in regions of low recombination which can also harbor genic regions with co-adapted alleles under selection, whereas the putatively deleterious variants may have been too detrimental to occur in ROH. The over-representation of functional regions in ROH adds to our knowledge on mechanisms leading to inbreeding depression but also has implications for how we measure inbreeding, particularly in declining wildlife populations.

## 1 Introduction

Under population declines, inbreeding reduces additive genetic variation and impacts long-term adaptive potential (Kardos et al. 2021), and so accurate measures of genetic erosion and understanding the potential fitness impacts on threatened species are imperative. As whole genome data is becoming available, we are better able to assess the impact of inbreeding across the genome and mechanisms leading to inbreeding depression (Kyriazis et al. 2025a; Kyriazis et al. 2025b; Szpiech et al. 2013; Stoffel et al. 2021; Kardos et al. 2023; Robledo-Ruiz et al. 2025). Studies in wildlife increasingly point towards a relationship between inbreeding as measured by runs of homozygosity (ROH) and fitness (Kyriazis et al. 2025a; Kyriazis et al. 2025b; Szpiech et al. 2013; Stoffel et al. 2021; Kardos et al. 2023; Robledo-Ruiz et al. 2025), highlighting the potential to develop reliable genomic indicators of vulnerability under declines (e.g. Kyriazis et al. 2025a). Clear knowledge gaps remain, however, including how varying recombination rates across genomes as well as the positions of functional elements such as genes impact how ROH affect fitness (an ‘outstanding question’ highlighted by Kyriazis et al. 2025a). ROH are known to vary across the genome due to demographic history, selection, and recombination rates (Gibson et al. 2006; Bosse et al. 2012; Pemberton et al. 2012; Kardos et al. 2017; Ceballos et al. 2018; Hewett et al. 2023), and to be enriched for deleterious variation (Szpiech et al. 2013; Zhang et al. 2015; Ceballos et al. 2018). Genes are also non-randomly distributed across the genome due to processes such as selection and the recombination landscape (Li et al. 2017; Marques, 2017; Ishigohoka et al. 2024), for example adaptive variants may become linked in lower recombination regions (Marques, 2017; Samuk et al. 2017; Yeaman & Whitlock, 2011). Detailed investigations of how ROH impact functional versus neutral portions of the genome in non-model species given the non-random distribution of both, as well as the interplay with demographic history, are therefore needed.

In this study, we aim to investigate 1) how different demographic histories have impacted levels of genetic diversity and inbreeding, 2) whether functional regions of the genome are more enriched in ROH than the overall genome and 3) whether this is dependent on the type of functional variant (i.e. putatively deleterious or potentially adaptive). To achieve this, we used high coverage whole genome sequences from caribou (*Rangifer tarandus*) found in the northern extreme of their North American distribution (Figure 1a) presenting different demographic histories and levels of inbreeding (Taylor et al. 2024). Caribou is a widespread and highly mobile species at risk in Canada and is currently divided into 11 extant Designatable Units (DUs), intraspecific conservation units defined by the Committee on the Status of Endangered Wildlife in Canada (COSEWIC, 2011). Our dataset represents three DUs which are listed as threatened or endangered in Canada (COSEWIC, 2011). In this study, we reconstructed genetic structuring and demographic history, as well as mapped ROH and measured overall genetic diversity. We then identified putatively functional regions using two different approaches (annotation of function using SnpEff (Cingolani et al. 2012) and the Direction of Selection statistic (Stoletzki and Eyre-Walker, 2011) to find genes with signatures of selection) to test whether genic regions overall, as well as those that are putatively functional and potentially deleterious, are over-represented in ROH when compared to overall inbreeding (F_ROH_). We predict that genic regions will be at a higher density and be over-represented within ROH when compared to the genome as a whole due to ROH persisting in regions of low recombination which may also favor alleles under selection (Nachman, 2002; Yeaman and Whitlock, 2011; Samuk et al. 2017; Marques, 2017). However, we also predict that putatively deleterious genes will be under-represented within ROH because of their potentially negative fitness consequences.

**FIGURE 1.**
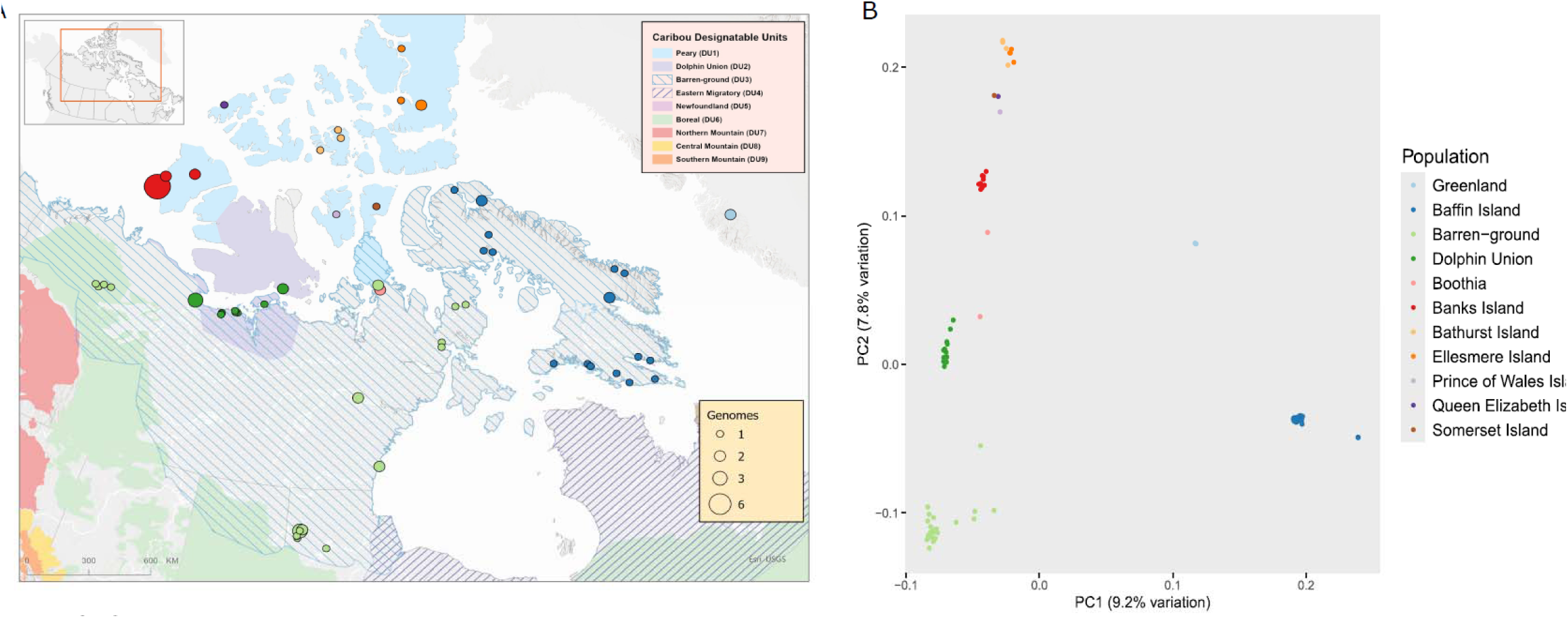
Map of the caribou samples used for whole genome sequencing (A) with the points colored by the clustering results of a PCA using the same samples (B).

## 2 Materials and Methods

### 2.1 Genome re-sequencing and filtering

We used 12 previous published genomes (NCBI accession numbers: PRJNA1040806, PRJNA634908, PRJNA694662, and PRJNA754521) with 72 newly sequenced genomes representing caribou from the barren-ground, Dolphin & Union, and Peary Designatable Units (Figure 1a; Table S1). For some analyses, we also used 5 previously published genomes from the distinct North American Lineage of caribou as an out-group (Taylor et al. 2024; NCBI accession numbers: PRJNA984705 and PRJNA634908). DNA extraction and quantification were performed as in previous studies (Taylor et al. 2024). Extracted DNA samples were sent for library preparation and sequencing at The Centre for Applied Genomics (TCAG) at the Hospital for Sick Children (Toronto, Ontario). The TruSeq PCR-free DNA Library Preparation Kit was used for library preparation, and samples were sequenced on an Illumina NovaSeq S4 using 150bp paired-end sequencing, with 12 samples per lane aiming for a coverage of ∼20X per sample. We followed the same mapping and filtering methods as used previously (Taylor et al. 2024; Delgado et al; 2025), although we aligned to the Svalbard reindeer reference genome (NCBI GenBank assembly GCA_949782905.1) which currently represents the most contiguous *Rangifer tarandus* genome assembly. All scripts for filtering and mapping of raw reads are available here: https://github.com/LisetteDelgado/Genomics-caribou/blob/main/raw_to_bam.md. Briefly, we trimmed and cleaned raw reads using Trimmomatic v.0.38 (Bolger et al. 2014) using a 4 base-pair sliding window approach to trim reads once the phred score dropped below 15. We then removed polyG tails using fastp (Chen et al. 2018) and aligned to the reference genome using Bowtie2 (Langmead & Salzberg, 2012) and converted SAM to BAM files which were also sorted using SAMtools (Li et al. 2009; Danecek et al. 2021). We then removed duplicates using GATK4 (McKenna et al. 2010).

We produced a jointly genotyped VCF file containing all individuals, with all code used to do so available here: https://github.com/LisetteDelgado/Genomics-caribou/blob/main/HighCov_bam_to_vcf.md. Bam files were indexed using SAMtools and converted to individual VCF files using GATK4. The individual VCF files were combined and then genotyped, separately for each chromosome, also using GATK4. The VCF file containing all individuals was filtered using VCFtoolsv0.1.16 (Danecek et al. 2011) to remove indels and sites with low-quality genotype calls (minGQ) and low-quality sites (minQ), removing those with scores below 20. We also removed sites with low depth (below 5) and depth higher than twice the average sequencing depth, so over 40X. We produced VCF files both including and excluding the five NAL caribou individuals. We then did a second round of filtering to remove all missing data for the VCF excluding the NAL individuals for population genomic analysis, which resulted in 15,644,101 SNPs. For the VCF including the five NAL caribou, we only included the autosomes and produced one file with all missing data removed as well as one allowing 5% missing data. These contained 13,307,370 and 58,277,686 SNPs, respectively.

### 2.2 Population genomic analyses, genetic diversity, and inbreeding

The scripts for all downstream analyses can be found here: https://github.com/BeckySTaylor/Arctic-caribou-analyses. We conducted principal component analyses using Plink v1.9 (Purcell et al. 2007). We used Plink to convert the VCF file into a BED file and then ran a PCA including all individuals. We also ran a PCA including only the Baffin Island caribou, as well as a PCA including only the mainland barren-ground, Peary, and Dolphin and Union caribou. Results were plotted in R Studio v. 2023.3.0.386. We used the BED dataset, excluding Greenland individuals due to low sample size, to run ADMIXTURE v.1.3.0 (Alexander et al. 2009) from K 1 to 6. We also estimated individual heterozygosity from the BAM files using mlRho v2.9 (Haubold et al. 2010) as was done previously (Taylor et al. 2024). The BAM files were filtered using SAMtools to remove sites with a mapping quality below 30 and a depth above 80X. Heterozygosity reconstructions using this method can be impacted by differences in sequencing depth, and we found that the six samples with very high depth in our study (over 25X) had much higher heterozygosity than the others from the same genetic populations, and so we re-ran those individuals after subsampling their BAM files to 15X (as described for the PSMC analysis).

We measured runs of homozygosity (ROH) using Plink with the optimized settings from Taylor et al. (2024), and so using: homozyg-snp 100, homozyg-density 20, homozyg-gap 1000, homozyg-window-snp 100, homozyg-window-het 1, homozyg-window-missing 5, homozyg-window-threshold 0.05, homozyg-het 3. We measured all ROHs over 100KB (homozyg-kb 100), as well as long ROHs over 1MB (homozyg-kb 1000), only using the autosomes, and calculated F_ROH_.

### 2.3 Demographic history

We reconstructed changes in effective population size over the last ∼100 generations using GONE (Santiago et al. 2020). As GONE cannot use all SNPs, we thinned the data set (not including the NAL individuals) in VCFtools so that no two SNPs were within 1000bp of one another in the dataset and to only include autosomal SNPs. This resulted in 1,736,204 possible SNPs to use for this analysis. We created ped and map Plink format files which were formatted for input into GONE and then ran the analysis using 1.04 for the recombination rate as was calculated for the red deer (Johnson et al. 2017), running 40 replicates and with hc=0.05. We ran the analysis for each population 100 times, each run using a maximum of 50,000 SNPs per chromosome and calculated the mean and confidence intervals for plotting in RStudio. We ran this analysis separately for each genetic population and only using those samples which were collected within one generation of each other. As such, we ran 10 Dolphin and Union caribou, 7 Baffin Island caribou, 25 mainland barren-ground, and 10 Banks Island Peary caribou. The other Peary caribou could not be included due to low sample size once excluding genetically differentiated samples and those sampled at different time periods.

We reconstructed historical changes in effective population size using the pairwise sequentially Markovian coalescent (PSMC; Li and Durbin, 2011) and Beta-PSMC (Liu et al. 2022). We first used seven individuals (one from each of the groups above) for test runs of different parameters within PSMC and Beta-PSMC given the advice from Hilgers et al. (2025) to ensure there were no artifacts in the results. For PSMC, we tested the parameters that were optimized previously for caribou genomes (Taylor et al. 2021; Taylor et al. 2024), and so using -t 5 -p “4+25*2+4+6”, as well as two modifications based on Hilgers et al. (2025), and so using -t 5 -p “2+2+25*2+4+6”, and -t 5 -p “1+1+1+1+25*2+4+6”, as they found that splitting up the recent time interval can remove artificial peaks. Hilgers et al. (2025) found Beta-PSMC to perform better, although not always avoiding the artifacts, and so we also ran Beta-PSMC using -t 5 -p 20*1. As we found the results from the test runs to be consistent between the different parameter settings (see Results), we subsequently used -t 5 -p “2+2+25*2+4+6” in PSMC as well as using Beta-PSMC. We analyzed 34 individuals: six from Baffin Island, seven from the mainland barren-ground caribou, the two Peary caribou from Boothia, five Peary caribou from Banks Island, seven of the Peary caribou from the rest of the range, five Dolphin and Union caribou, and the two Greenland caribou. We filtered the BAM files to remove sites with a mapping quality below 30 using Samtools and then, due to the effect of depth on PSMC reconstructions, we subsampled all included individuals to 15X. We made a consensus fastq file for each caribou using BCFtools v1.13 (Danecek et al. 2021), filtering to remove sites with a depth below 7X and over 30X (less than half or over double the average depth). We used ‘C50’ to downgrade the mapping quality for reads containing excessive mismatches, and the consensus fastq was converted into an input file for PSMC (using the “fq2psmcfa” command).

We ran PSMC using -t 5 -p “2+2+25*2+4+6” as well as using Beta-PSMC. All results were plotted using a mutation rate of 1.1e-08 as calculated for reindeer (Chen et al. 2019) and a generation time of 8 years (COSEWIC).

### 2.4 Functional Sites

To find putatively functional regions of the genome, we used two approaches using a VCF file allowing 5% missing data to increase the number of SNPs and filtering only for biallelic sites, all using VCFtools, resulting in 56,744,794 SNPs. Firstly, we used SnpEff (Cingolani et al. 2012) to annotate the VCF file using the annotation for the genome assembly. We grouped our individuals into genetic populations based on the results from population genomic and demographic analyses retaining those where we had at least 10 individuals, and so included Baffin Island (18 caribou), mainland barren-ground (29 caribou), Banks Island (10 caribou), Peary caribou excluding Banks and Boothia (11 caribou), and Dolphin and Union (12 caribou). We used SNPsift to produce VCF files for each population where at least one individual in that population had the alternate allele at a site annotated as 1) loss of function (LOF), 2) high impact, 3) moderate impact, and 4) low impact (synonymous) variants from all genes across the genome.

For a second approach, we followed the study by Mathur et al. (2023) and calculated the Direction of Selection (DoS; Stoletzki and Eyre-Walker, 2011) statistic on all genes to find those putatively under positive (top 10% of the distribution) and negative (bottom 10% of the distribution) selection. For each gene, the DoS was calculated as:

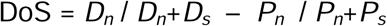

Where *D_n_* is the number of nonsynonymous substitutions between Arctic caribou and an outgroup, here the caribou from the North American Lineage (NAL; Taylor et al. 2024), *D_s_* is the number of synonymous substitutions between Arctic caribou and the NAL caribou within the gene, *P_n_* is the number of nonsynonymous polymorphisms within the Arctic caribou, and *P_s_* is the number of synonymous polymorphisms within the Arctic caribou. As with Mathur at al. (2023), we restricted our analysis to genes where *P_n_* + *D_n_* ≥ 4.

We used SNPsift to extract nonsynonymous and synonymous sites into separate VCF files again grouping our individuals into genetic populations. We used Claude.ai to write a custom script to calculate the statistic on all qualifying genes (scripts are available on GitHub: https://github.com/BeckySTaylor/Arctic-caribou-analyses). We took the highest 10% of values as our possible adaptive variants and the bottom 10% as the putatively deleterious variants (following Mathur et al. 2023).

### 2.5 ROH overlaps with functional diversity

To understand whether runs of homozygosity are enriched in functional regions of the genome, we calculated the proportion of the genes in the different functional categories overlapping with ROH regions, when compared to F_ROH_ over the whole genome. We did this firstly for those genes annotated by SNPeff as having either LOF, high, moderate, or low impact variants, as well as using our second approach for the genes in the top 10% and bottom 10% of the DoS distribution, all of the genes included in the DoS calculation and those with a DoS score of 0.

We also calculated this separately for all ROHs over 100KB, as well as long ROHs over 1MB. To do this, we converted the Plink ROH outputs into bed files for the co-ordinates of the ROHs in all individuals for both the shorter and longer categories. We also converted the SNPeff extracted genes and the DoS outputs for each functional category above into bed files and used the Bedtools v2.3 (Quinlan & Hall, 2010) ‘intersect’ function to find which genes overlap with ROHs for each caribou. We then calculated what proportion of the genes are in ROH compared to the total number of genes in that category to compare with F_ROH_.

To statistically test whether as F_ROH_ increases, the enrichment of genes in ROH increases (or does a deviation from a 1:1 relationship grow as F_ROH_ increases), we used mixed models in R accounting for population structure as a random effect (scripts are available on GitHub: https://github.com/BeckySTaylor/Arctic-caribou-analyses).

### 2.6 Gene density within and outside of ROH

To test whether there is a difference in the density of genes within vs outside ROH, we calculated gene densities as: Density In = Total number of genes within ROH / Cumulative length of ROH Density Out = Total number of genes outside ROH / Cumulative length of genome outside ROH

We calculated this for each population separately and did a paired Wilcoxon signed-rank test in R Studio between the density inside and outside ROH for both 100Kb and 1MB. As above, we did this for those genes annotated by SNPeff as having either LOF, high, moderate, or low impact variants, as well as for the genes in the top 10% and bottom 10% of the DoS distribution, all of the genes included in the DoS calculation and those with a DoS score of 0. As for each category we run the statistical test five times (once per population), we applied a Bonferroni correction and assume a significance threshold of p=0.01.

## 3 Results

### 3.1 Population structure of Arctic Caribou

Our whole genome sequences had an average sequencing depth ranging from 12.80-37.83 after filtering (overall mean 21.52X and median 20.85X; Table S1; Figure 1a). The population genomic analyses revealed that Baffin Island caribou were the most genetically divergent, separating along PC1 in the PCA and from all other individuals at K=2 using ADMIXTURE (Figure 1b; Figure S1). Greenland sat in between Baffin Island and all other individuals along PC1 (Figure 1b). A geographical cline is reconstructed along PC2 with Peary caribou at the top (Figure 1b). Banks Island individuals separated from the other Peary caribou and Boothia individuals were intermediate between Banks Island and Dolphin & Union caribou, and the mainland barren-ground individuals clustered below (Figure 1b). Cross-validation error scores were similar for K1-3 in ADMIXTURE (0.21197 to 0.21632), and the results for K=3 separated Baffin Island, the mainland barren-ground caribou, and Peary caribou into three clusters with Dolphin & Union and the two Peary caribou individuals from Boothia representing admixed groups between Peary and mainland barren-ground (Figure S1). For K-4, Dolphin & Union caribou separated into their own cluster with Banks Island being admixed between Dolphin & Union and other Peary individuals, and with the two Boothia individuals being admixed between mainland barren-ground and other Peary individuals, although the cross-validation error was higher (0.22642; Figure S1).

### 3.2 Genetic diversity, inbreeding, and demographic history

Levels of heterozygosity varied amongst the Arctic caribou genetic groups. As found before (Taylor et al. 2024) the two Greenland caribou had extremely low heterozygosity when compared to all others (0.00102 and 0.00109) and so were excluded from the figure. For the other groups, heterozygosity was much lower for Baffin Island as well as for Peary caribou excluding those from Banks Island and Boothia (our so called ‘other Peary’ group; Figure 2a). The other groups had high heterozygosity, particularly the mainland barren-ground and Boothia Peary caribou (Figure 2a). These results were reflected in the levels of inbreeding, with overall F_ROH_ (including all ROH over 100KB) highest in Greenland caribou (0.63 and 0.64). F_ROH_ was also high in Baffin Island (0.16-0.22) and the other Peary caribou (0.10-0.25), and extremely low in mainland barren-ground caribou (0.01-0.03), with the other groups intermediate (0.03-0.10; Figure 2b). A different pattern emerges when measuring ROHs over 1MB. Greenland caribou still had the highest level of inbreeding (F_ROH_ of 0.15 and 0.16), however most Baffin Island caribou demonstrated reasonably low levels of inbreeding (0.00-0.01) except for two individuals from the northern part of the island (F_ROH_ of 0.08 for both, clear outliers for Baffin Island on Figure 2c). The other Peary caribou had a much larger range of inbreeding though generally higher than all other groups excluding Greenland (F_ROH_ from 0.00-0.12; Figure 2c).

**FIGURE 2.**
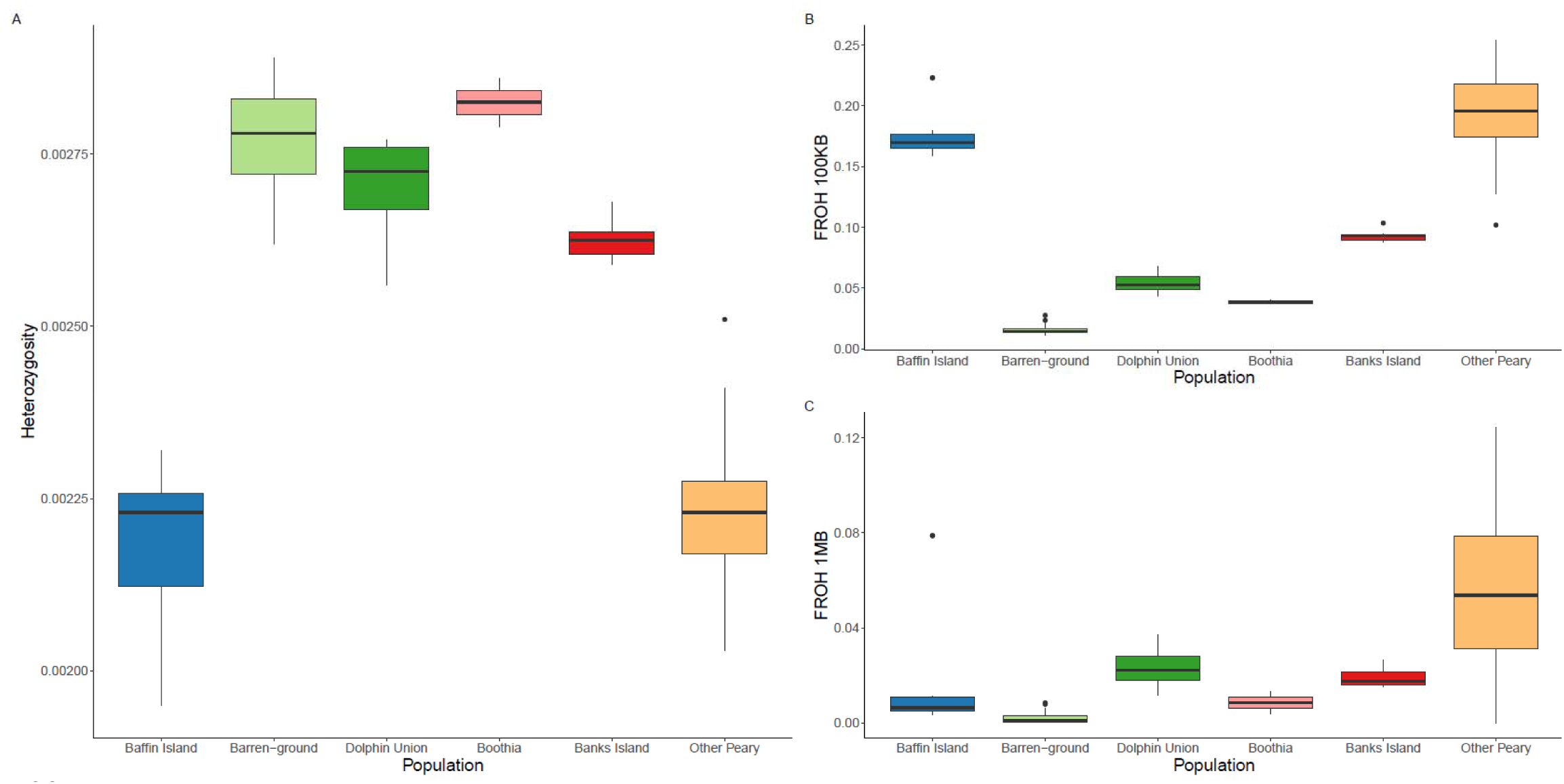
Measures of heterozygosity (A) as well as F_ROH_ including all ROH over 100KB (B) as well as all ROH over 1MB (C).

Test runs of PSMC for historical demographic history reconstruction showed similar results amongst parameter combinations (Figure S2), and so we ran 34 individuals in PSMC using the recommended settings from Hilgers et al. (2025) as well as in Beta-PSMC.

Reconstructions were largely similar between individuals indicating similar demographic histories prior to 10kya. All effective population sizes (Ne) start to increase around 150kya and reach a peak around 50-70kya, followed by a large decline ending around the Last Glacial Maximum (25-30kya; Figure S3 and S4). There was some variation in the peak Ne, especially amongst the other Peary caribou with an individual from Ellesmere Island having a lower peak Ne than the others (Figure S3 and S4).

Reconstructions of demographic history over the last 100 generations using GONE (Santiago et al. 2020) showed larger differences between the genetic populations, especially for the mainland barren-ground caribou which represent larger effective population sizes than the other groups throughout (Figure 3a). The reconstruction was not successful for 1-3 generations ago as the numbers were always identical to generation 4, and so we excluded those time points. We also acknowledge that the dates we present are likely rough estimates and should be interpreted as such, especially for more recent time intervals. The mainland barren-ground caribou slowly declined until around 50 generations ago, whereupon they entered a steep decline leveling out at an Ne of around 30,000 between ∼42-28 generations ago. After this time, the effective population size increased and then leveled out to around 400,000 at four generations ago (which would have been around 1975 given a generation time of 8 years and when the samples were collected; Figure 3a). Baffin Island caribou have a different recent demographic history with a long-term decline to an effective population size of approximately 7,000, followed by an increase starting around 40 generations ago up until 4 generations ago when the effective population size was around 20,000 (which would equate to roughly the late 1980’s; Figure 3b). The Dolphin & Union caribou had a steady Ne until around ∼35 generations ago whereupon they had a steep decline from approximately 18,000 to as low as around 300.

**FIGURE 3.**
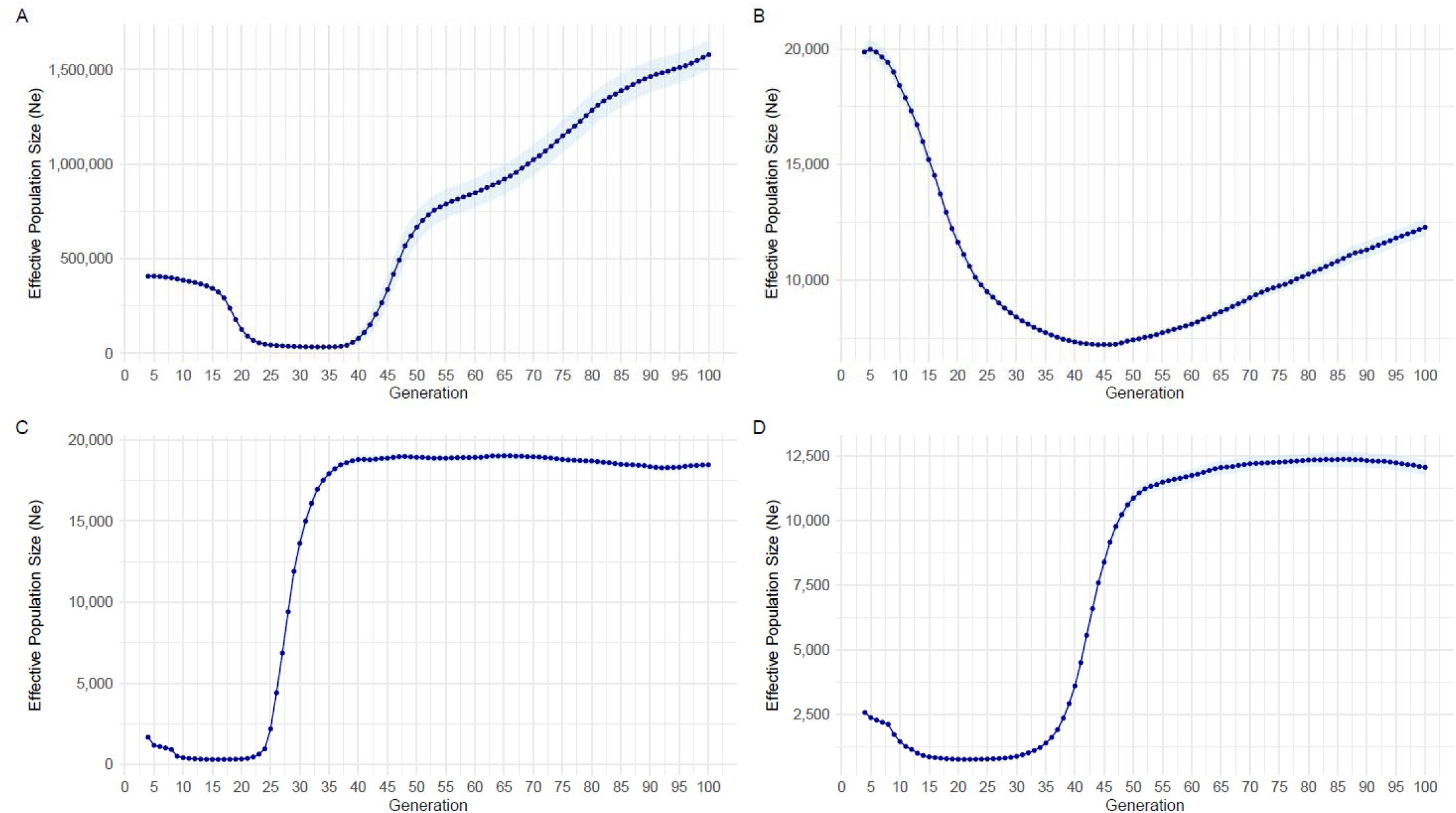
Demographic history reconstruction over the last 100 generations for the mainland barren-ground caribou (A), Baffin Island caribou (B), Dolphin and Union caribou (C), and Peary caribou from Banks Island (D).

There was a slight increase between 4-8 generations ago where the Ne reached ∼1,700 (representing the Ne approximately during the 1980s; Figure 3c). Banks Island Peary caribou had a similar trajectory to Dolphin & Union although with an earlier timing of the decline which occurred around 50 generations ago levelling out at an Ne of approximately 800. There was a slight increase between ∼4-12 generations ago with Ne at ∼2,500 (in around the 1960’s; Figure 3d).

### 3.3 Functional diversity correlates with ROH

Overall, ROH proportions within genes were highly correlated with F_ROH_ (R^2^ = 0.94 – 1.00; Figure 4 and S5). When looking at ROHs over 100KB, the proportion of genes with low and moderate impact variants in ROH increased disproportionately with FROH, such that the deviation from the expected 1:1 relationship grew significantly larger at higher levels of inbreeding (linear mixed model, deviation ∼ FROH + (1|Population): β = 0.101 ± 0.029, t = 3.50, p < 0.001 and β = 0.122 ± 0.025, t = 4.95, p < 0.001 respectively, confidence interval on the slope not spanning zero for both; Figure 4a and b), indicating that highly inbred individuals carry a higher proportion of these variants within ROH than expected from overall ROH coverage across the genome alone. However, for the genes containing high impact and LOF variants there was not a significant deviation from the 1:1 relationship indicating that these genes were not over-represented in ROH (β = 0.032 ± 0.028, t = 1.158, p = 0.298 and β = 0.032 ± 0.033, t = 0.976, p = 0.391 respectively, confidence interval spans 0 for both: Figure 4c and d).

**FIGURE 4.**
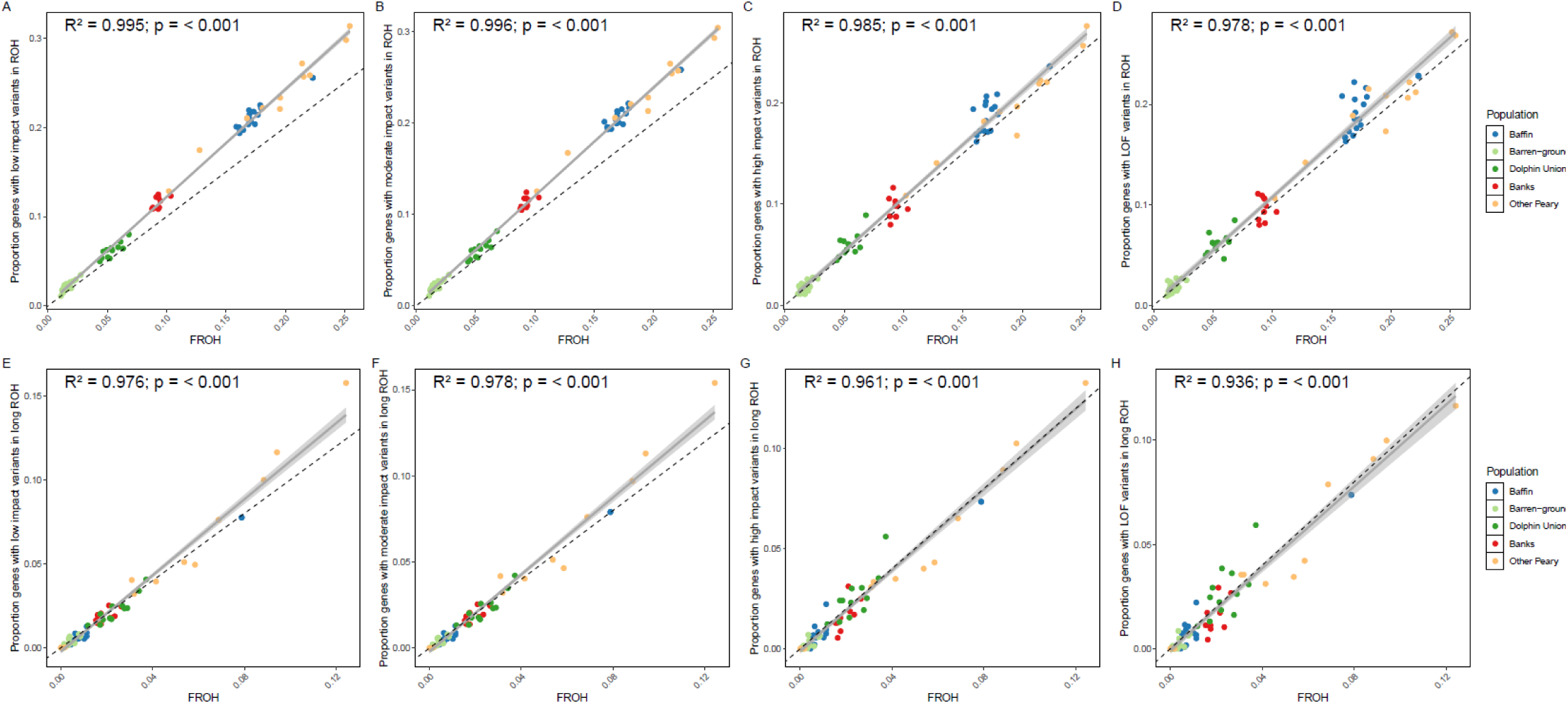
Correlations of genome-wide F_ROH_ against F_ROH_ within the genes of different functional categories from SnpEff. All ROH over 100KB are shown along the top (A to D) and only those over 1MB along the bottom (E to H), and with the genes containing low impact (A and E), moderate impact (B and F) high impact (C and G), and LOF (D and H) variants.

For the genes used in the DoS analysis, the relationship between F_ROH_ and all genes, as well as those in the top and bottom 10% of the distribution increased disproportionately with F_ROH_ (β = 0.083 ± 0.026, t = 3.194, p < 0.001, β = 0.166 ± 0.021, t = 7.843, p < 0.001, and β = 0.110 ± 0.015, t = 7.343, p < 0.001 respectively and confidence interval not spanning zero for all; Figure S5a, b, and c). The genes with a DoS score of 0 also showed a positive but slightly statistically non-significant relationship (β = 0.049 ± 0.016, t = 3.000, p = 0.070 with the confidence interval not spanning zero; Figure S5d).

For longer ROHs (over 1MB) we also find that the proportion of genes with low and moderate impact variants in ROH increased disproportionately with FROH (β = 0.141 ± 0.023, t = 6.134, p < 0.001 and β = 0.126 ± 0.021, t = 5.918, p < 0.001 respectively, confidence interval on the slope not spanning zero for both; Figure 4e and f) whereas the genes with high impact and LOF variants do not and with the LOF variants demonstrating a negative but non-significant relationship (β = 0.012 ± 0.026, t = 0.451, p = 0.656 and β = −0.020 ± 0.034, t = −0.607, p = 0.547 respectively, confidence interval spans 0 for both; Figure 4g and h). When looking at the genes for the DoS statistic which are in long ROH, for all genes, as well as those in the top 10% and with a score of 0, the distribution increased disproportionately with FROH (All genes: β = 0.044 ± 0.016, t = 2.771, p = 0.011, top 10%: β = 0.118 ± 0.023, t = 5.088, p < 0.001, DoS score 0: β = 0.070 ± 0.020, t = 3.447, p < 0.01 and confidence interval not spanning zero for all; Figure S5a, c, and d). However, those in the bottom 10% had a significant negative relationship representing the opposite pattern (β = −0.064 ± 0.023, t = −2.822, p < 0.01 and confidence interval not spanning zero; Figure S5f). Full model outputs are available on GitHub (https://github.com/BeckySTaylor/Arctic-caribou-analyses).

### 3.4 Gene density and ROH

The density of genes categorized as low and moderate impact was significantly higher within ROH than outside of ROH 100KB or longer in length across all populations (Figure 5). Gene density was much closer for the genes containing high impact and LOF variants, though still higher within ROH for Baffin Island, and higher but not significant for Dolphin & Union and Peary caribou (Figure 5). Similarly, gene density was significantly higher for almost all populations for all genes included in the DoS calculation, those with a score of 0, and those in the top 10% of the distribution, the exception being for Dolphin & Union caribou which were only significant when including all genes and Banks Island which were not significantly different for the genes within the top 10% (Figure S6 A, C, and D). As with SnpEff, weaker differences are seen for the putatively deleterious variants, with only Peary and Baffin Island showing a statistically significant difference for genes in the bottom 10% (Figure S6B).

**FIGURE 5.**
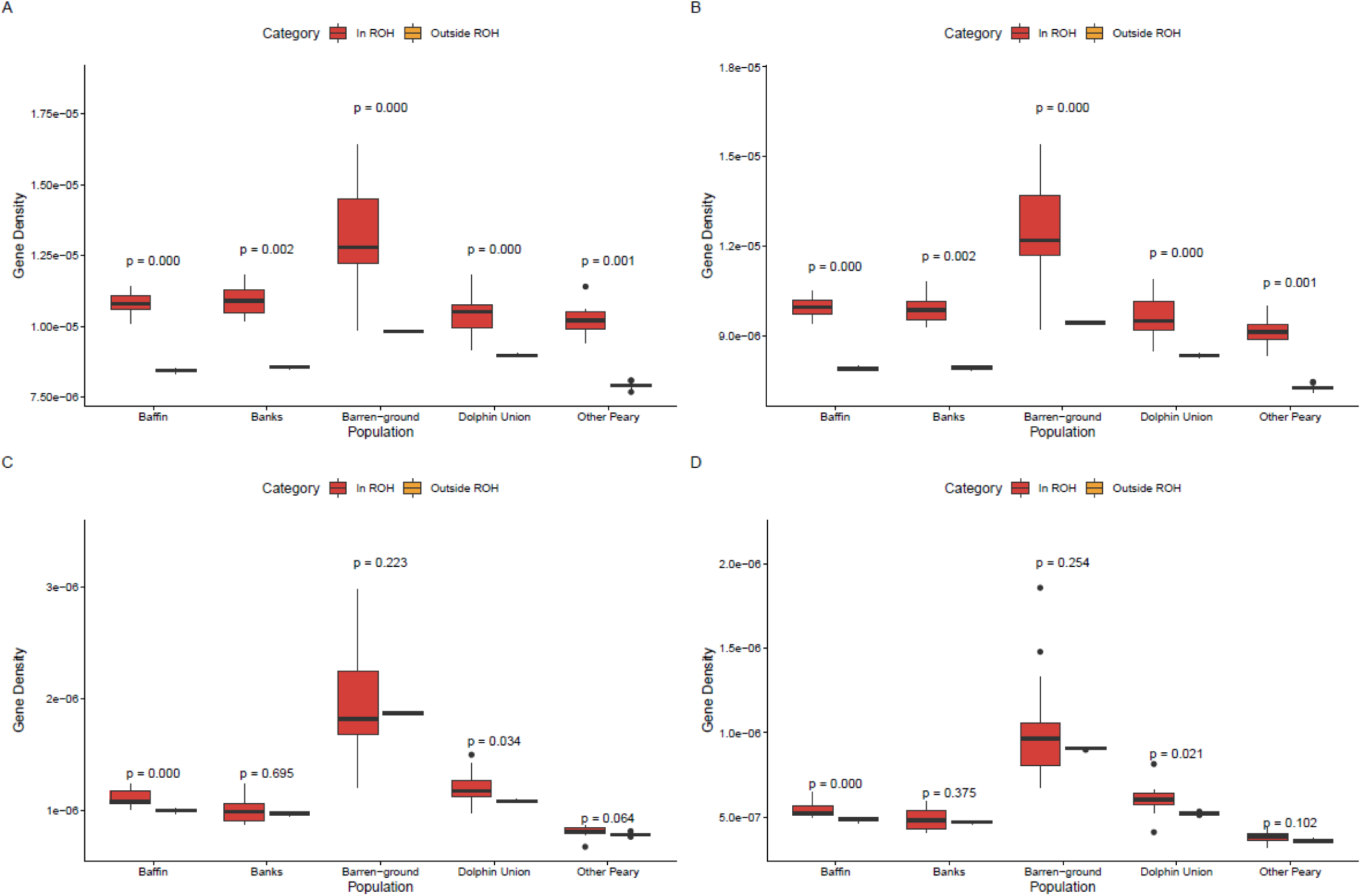
The density of genes within vs outside ROH over 100KB showing the p value of a paired Wilcoxon signed-rank test for each population and for the genes containing low impact (A), moderate impact (B) high impact (C), and LOF (D) variants.

A different pattern emerges when only including ROHs which are at least 1Mb. The mainland barren-ground caribou always have a significantly higher density of genes outside of ROH regardless of the method used although this population demonstrates almost no long ROH which explains this pattern (Figures 6 and S7). For the SnpEff categories, most comparisons show no statistical difference between the density within and outside of ROH, except for Baffin Island which has a higher density outside of ROH for genes containing low and moderate impact variants (Figure 6). When using the DoS statistic, almost all comparisons show no significant difference between gene density within and outside of ROH except for Baffin Island where density is higher outside of ROH for all genes and those with a score of 0 (Figure S7).

**FIGURE 6.**
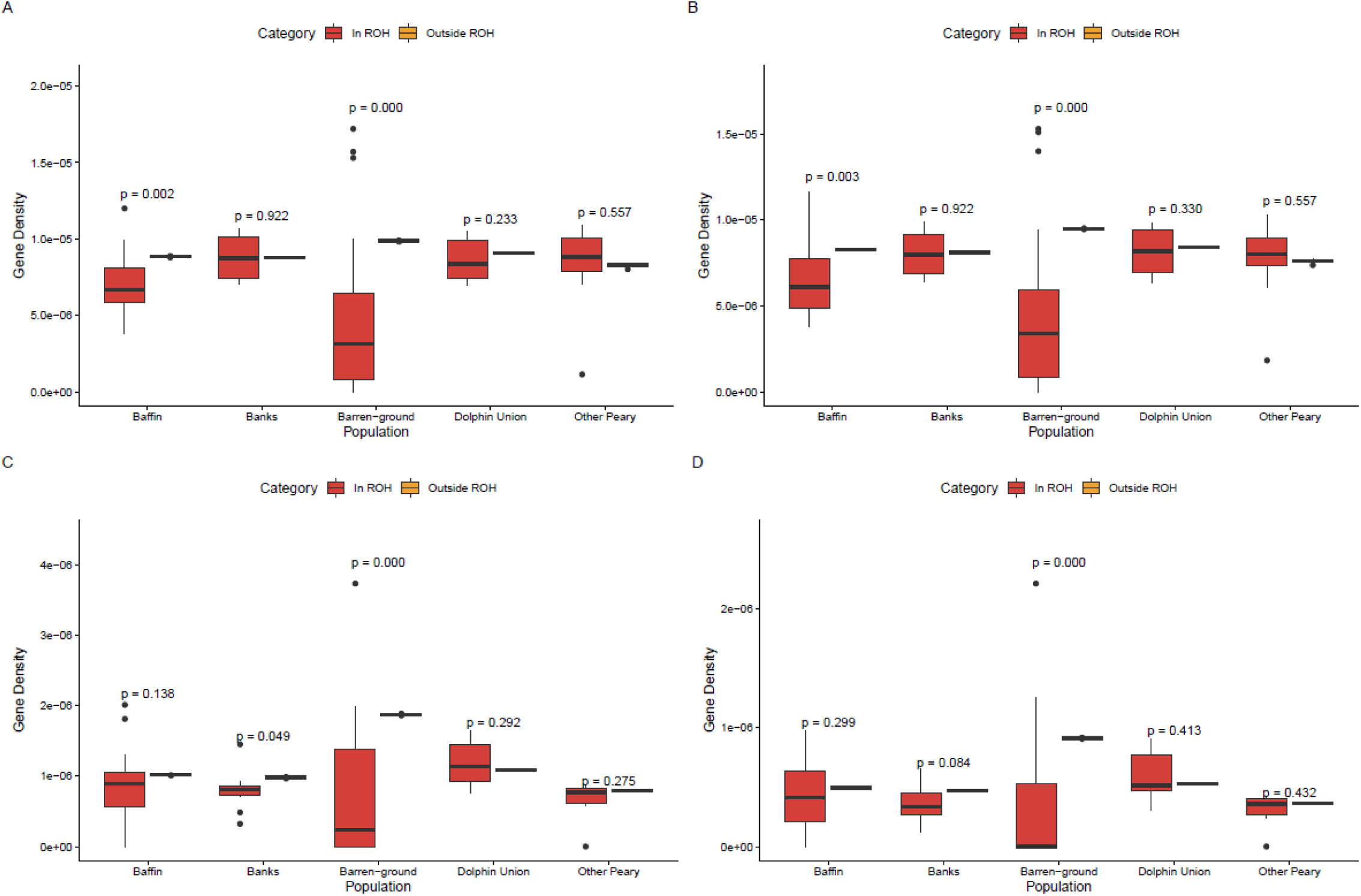
The density of genes within vs outside ROH over 1MB showing the p value of a paired Wilcoxon signed-rank test for each population and for the genes containing low impact (A), moderate impact (B) high impact (C), and LOF (D) variants.

That Baffin Island often showed higher density outside of ROH, as do the mainland barren-ground, is likely also explained by their low numbers of long ROH; Baffin Island show high overall inbreeding and low diversity due to a historical bottleneck with many shorter ROH (Figure 2 and 3b).

## 4 Discussion

Baffin Island caribou, despite being the same DU as the mainland barren-ground caribou, are genetically distinct. Barren-ground caribou from the mainland have retained a large Ne over time with high genetic diversity and no inbreeding, whereas Baffin Island caribou have a different demographic history with signatures of a historical bottleneck (in the GONE analysis and with many shorter ROHs) which has resulted in lowered overall genetic diversity. Peary caribou separated into different genetic clusters, with Banks Island caribou distinct from the higher Arctic Peary individuals and with some admixture with Dolphin & Union caribou, which has been previously detected (Klütcsh et al. 2017). Some higher Arctic Peary caribou have signatures of more recent inbreeding and longer ROH and generally have lower genetic diversity. Peary caribou from Boothia and Banks Island as well as the Dolphin & Union caribou have high genetic diversity despite, for example, the known historical bottleneck that occurred in the Dolphin & Union herd (COSEWIC, 2017; and reflected in the GONE analysis). This is likely due to admixture boosting genetic diversity. Overall, the Arctic caribou represented genetically differentiated groups with unique demographic histories and a range of overall genetic diversity and inbreeding, giving an interesting dataset to examine relationships between functional diversity and ROH.

Measures of inbreeding resulting from strong genetic erosion are especially meaningful given the potential fitness effects of ROH (Kyriazis et al. 2025a; Kyriazis et al. 2025b; Szpiech et al. 2013; Stoffel et al. 2021; Kardos et al. 2023; Robledo-Ruiz et al. 2025). More research is needed to uncover how ROH interplay with genomic architecture and regions under selection.

We found genic regions to be over-represented within ROH as inbreeding level increased when looking at all genes in the genome with enough variant sites to be included in the analysis (i.e. *P_n_*+ *D_n_* ≥ 4) regardless of their DoS score. We also found this pattern with genes containing alternate alleles annotated as low impact (i.e. synonymous variants and so potentially largely neutral; Figure 4), for genes containing alternate alleles annotated as moderate impact (e.g. synonymous mutations and so putatively under selection; Figure 4), as well as for almost all the DoS sub-categories investigated (the genes in the top 10% and with a score of 0 always retaining an increase in genes in ROH as FROH increases; Figure S5). Further, gene densities were higher within ROH (when including all ROHs over 100KB) than outside of them for most DoS categories and low and moderate impact variants (Figure 5 and S6). These patterns are likely due to a combination of linkage disequilibrium, recombination rates, and selection (Ceballos et al. 2018; Gibson et al. 2006; Pemberton et al. 2012; Hewett et al. 2023; Kardos et al. 2017). ROH break down more slowly and thus are retained at higher frequency in regions of low recombination (Ceballos et al. 2018; Gibson et al. 2006). Genic regions are also non-randomly distributed along the genome and are often more conserved as mutations may result in changes to protein function (Pemberton et al. 2012).

In many vertebrates, the PRDM9 gene has been proposed to determine recombination hotspot locations and may cause recombination to occur outside of genic regions to prevent deleterious mutations (Brazier and Glémin, 2024), and this putative gene has been localized in the annotated caribou genome assembly. Regions of high linkage and low recombination may generate non-random associations between variants, potentially leading to the accumulation of adaptive alleles in low recombination regions (Nachman, 2002; Yeaman and Whitlock, 2011; Samuk et al. 2017; Marques, 2017). Coupled together, the recombination landscape may favor ROH to accumulate more readily in genic regions, including highly adaptive regions given that recent positive selection can also lead to ROH islands (Ceballos et al. 2018; Pemberton et al. 2012; Kardos et al. 2017).

In exception to the above patterns, we found that genes containing alternate alleles annotated as high impact and LOF, which are often assumed to be putatively deleterious in studies of genetic load (e.g. de Valles-Ibáñez et al. 2016; Tensen et al. 2026, Grossen et al 2020; von Seth et al. 2021), are not overly enriched in ROH as inbreeding level increases. The results were similar for the density of genes which, overall, were not as high in the deleterious categories within ROH. Populations demonstrating higher levels of inbreeding, however, had increased within ROH gene density of putatively deleterious variants when looking at all ROH over 100KB, particularly Baffin Island and the other Peary genetic populations. These results indicate potential selection against deleterious variants, which are often (partially) recessive (Ceballos et al. 2018; Grossen et al. 2020), from becoming homozygous and reducing fitness, but that genetic drift and inbreeding due to small population sizes may have reduced the efficacy of selection in Baffin Island and the higher Arctic Peary caribou (López-Cortegano et al. 2021; Grossen and Ramakrishnan, 2024), as has been seen in other wildlife undergoing declines such as beluga whales (Orton et al. 2026). It is worth noting that genes containing moderate impact variants were overrepresented in ROH as inbreeding increased and did not show reduced ROH gene densities. Non-synonymous variants are also often assumed to be putatively deleterious (Orton et al. 2026; Tensen et al. 2026) and previous studies have suggested that selection is effective at purging strongly deleterious variants, but that more mildly deleterious ones can accumulate and may lead to inbreeding depression (Grossen et al. 2020; Femerling et al. 2023; Grossen and Ramakrishnan, 2024).

When considering longer ROHs, only those over 1MB, the putatively deleterious variants were also not over-represented in ROH showing the same patterns as above, but the density of genes was generally no longer different inside vs outside of ROH although we had a low number of individuals with long ROH and so further studies will be needed to replicate this result. Short ROH may accumulate more weak deleterious mutations due to the regions in which they occur having lower recombination rates which weakens the efficacy of selection (Pan and Szpiech, 2026). A similar process may explain why shorter ROH, which are more likely to have persisted in regions of low recombination, have higher gene densities in our data. It could also be that longer ROH due to recent inbreeding have a larger impact on fitness and thus are under stronger selection (Kyriazis et al. 2025a), although a meta-analysis quantifying F_ROH_-fitness associations suggested that including all ROH lengths, rather than only long ROH, detected stronger inbreeding depression and indicates the importance of overall genetic load (Clarke et al. 2026).

As highlighted in Robinson et al (2023), we are gaining a better understanding of the processes that lead to reductions in fitness when a population declines and the factors that increase vulnerability to the effects of deleterious variation. Evidence suggests that long-term large population sizes lead to a high masked load, and so large populations that undergo sharp declines may be the most vulnerable to the effects of strongly deleterious variants (Robinson et al. 2023; Orton et al. 2026). Caribou have a high historical Ne leading to a high genetic load (Taylor et al. 2024), and we detected some recent inbreeding in Peary caribou as well as evidence of a bottleneck which has occurred on Baffin Island lowering genetic diversity. The caribou on Baffin Island have subsequently undergone another sharp decline beginning in the 1990’s (Ringrose, 2022) which was not yet detectable in our GONE analysis but means that further genetic erosion may occur. Given the enrichment of genic regions and high gene densities within ROH, especially for Baffin Island and Peary caribou, it will be important support population recoveries and ensure that natural connectivity is maintained among the Arctic Islands.

Our understanding of how and when ROH impact fitness is an emerging field (Kyriazis et al. 2025a). That F_ROH_ is proportionately higher in genic regions is perhaps not surprising given patterns of recombination and selection but has rarely been explicitly tested, especially for wildlife species. Given our findings, an interesting next step would be to test whether genic F_ROH_ even better predicts fitness loss and thus inbreeding depression risk in species where fitness data is available. Further, we did not investigate the relationship between signatures of inbreeding on regions of the genome such as regulatory regions which can also be important determinants of fitness (Chen et al. 2025). Overall, we demonstrate that ROH have a non-random distribution across the genome with respect to functional regions in a non-model species adding to our knowledge how ROH may intersect with fitness in wild populations.

## Author contributions

R.S.T. and M.M. designed research, R.S.T analyzed data and wrote the paper, P.J.W. aided lab analysis, S.K. aided data analysis, J.R., L-M.L., M.G., and V.T. provided samples, M.M., S.K., J.R., L-M.L., M.G., V.T. and P.J.W. edited the paper.

## Acknowledgements

Samples were collected from the Ahiak, Bluenose West, Lorillard, Qamanirjuaq and Dolphin and Union caribou herds by local harvesters, through their Hunters and Trappers Organizations, under the Northern Contaminants Program project ‘Contaminants in Arctic Caribou’. We would like to thank Bridget Redquest and Austin Thompson for technical support in the laboratory and all who contributed to the field collection of samples. We would also like to thank the Digital Research Alliance of Canada for their high-performance computing resources.

## Funding

Funding from this research was provided by the Government of Canada’s Genomics Research and Development Initiative (GRDI).

## Conflicts of interest

None declared.

## Data Availability Statement

Raw sequence data are available on the NCBI (accession numbers PRJNA1040806, PRJNA634908, PRJNA694662, and PRJNA754521) or will be by the time of publication (under PRJNA1442171). All scripts for data analysis are available on GitHub: https://github.com/LisetteDelgado/Genomics-caribou/ for mapping and filtering of raw reads and https://github.com/BeckySTaylor/Arctic-caribou-analyses for all downstream analyses.

## Notes

https://github.com/BeckySTaylor/Arctic-caribou-analyses

### Competing Interest Statement

The authors have declared no competing interest.

