## Supplementary table and figures for "Over-representation of functional genomic regions in runs of homozygosity"

**Table S1.** Sample ID, Designatable Unit (DU), location or herd name, and sequencing depth information for each genome sequence.

| **PCID** | **DU** | **Location/Herd** | **Sequencing depth** |
| --- | --- | --- | --- |
| 23507 | Barrenground | Baffin Island | 13.5041 |
| 23508 | Barrenground | Baffin Island | 21.269 |
| 34551 | Barrenground | Baffin Island | 23.2918 |
| 34553 | Barrenground | Baffin Island | 23.2415 |
| 56175 | Barrenground | Baffin Island | 17.9602 |
| 56176 | Barrenground | Baffin Island | 22.8166 |
| 56177 | Barrenground | Baffin Island | 14.7491 |
| 56178 | Barrenground | Baffin Island | 26.7541 |
| 56179 | Barrenground | Baffin Island | 24.6834 |
| 56180 | Barrenground | Baffin Island | 20.9477 |
| 56181 | Barrenground | Baffin Island | 20.9911 |
| 56182 | Barrenground | Baffin Island | 19.2942 |
| 56183 | Barrenground | Baffin Island | 22.9982 |
| 56184 | Barrenground | Baffin Island | 12.828 |
| 57232 | Barrenground | Baffin Island | 16.6929 |
| 57233 | Barrenground | Baffin Island | 13.1523 |
| 58734 | Barrenground | Baffin Island | 21.4443 |
| 58740 | Barrenground | Baffin Island | 18.5566 |
| 56185 | Barrenground | Ahiak | 20.5979 |
| 56186 | Barrenground | Ahiak | 19.8073 |
| 27177 | Barrenground | Bluenose West | 37.8253 |
| 27186 | Barrenground | Bluenose West | 35.7564 |
| 57238 | Barrenground | Bluenose West | 14.2395 |
| 57239 | Barrenground | Bluenose West | 15.7823 |
| 57234 | Barrenground | Lorillard | 12.7971 |
| 57235 | Barrenground | Lorillard | 13.5102 |
| 21331 | Barrenground | Qamanirjuaq | 17.914 |
| 21332 | Barrenground | Qamanirjuaq | 35.9038 |
| 21334 | Barrenground | Qamanirjuaq | 20.7193 |
| 21337 | Barrenground | Qamanirjuaq | 20.8538 |
| 21339 | Barrenground | Qamanirjuaq | 21.9716 |
| 21340 | Barrenground | Qamanirjuaq | 19.1255 |
| 21343 | Barrenground | Qamanirjuaq | 22.286 |
| 21347 | Barrenground | Qamanirjuaq | 18.4717 |
| 21348 | Barrenground | Qamanirjuaq | 18.2985 |
| 21350 | Barrenground | Qamanirjuaq | 35.4208 |
| 21351 | Barrenground | Qamanirjuaq | 17.1572 |
| 21357 | Barrenground | Qamanirjuaq | 22.1369 |
| 21360 | Barrenground | Qamanirjuaq | 26.5648 |
| 21367 | Barrenground | Qamanirjuaq | 18.6528 |
| 21371 | Barrenground | Qamanirjuaq | 18.4892 |
| 57236 | Barrenground | Qamanirjuaq | 12.858 |
| 57237 | Barrenground | Qamanirjuaq | 18.8593 |
| 57240 | Barrenground | Wager Bay | 14.0284 |
| 57241 | Barrenground | Wager Bay | 17.9366 |
| 57242 | Barrenground | Wager Bay | 14.0579 |
| 57243 | Barrenground | Wager Bay | 17.7212 |
| 32527 | Dolphin and Union | Victoria Island | 22.2513 |
| 32529 | Dolphin and Union | Victoria Island | 17.4511 |
| 58712 | Dolphin and Union | Kugluktuk | 21.3599 |
| 58713 | Dolphin and Union | Kugluktuk | 19.8299 |
| 58715 | Dolphin and Union | Kugluktuk | 19.5109 |
| 58719 | Dolphin and Union | Kugluktuk | 20.4857 |
| 58721 | Dolphin and Union | Kugluktuk | 22.7323 |
| 58722 | Dolphin and Union | Kugluktuk | 19.4509 |
| 58723 | Dolphin and Union | Bathurst Inlet | 21.8184 |
| 58725 | Dolphin and Union | Kugluktuk | 21.6403 |
| 58726 | Dolphin and Union | Kugluktuk | 22.5411 |
| 58727 | Dolphin and Union | Kugluktuk | 22.1368 |
| 41660 | Greenland | Kangerlussuaq | 32.9043 |
| 41667 | Greenland | Kangerlussuaq | 29.552 |
| 34504 | Peary | Banks Island | 22.3763 |
| 34506 | Peary | Banks Island | 25.8559 |
| 34566 | Peary | Banks Island | 22.5449 |
| 34569 | Peary | Banks Island | 23.6964 |
| 34571 | Peary | Banks Island | 25.2578 |
| 34573 | Peary | Banks Island | 21.5813 |
| 34584 | Peary | Banks Island | 20.3352 |
| 34585 | Peary | Banks Island | 21.3446 |
| 34586 | Peary | Banks Island | 22.2492 |
| 34588 | Peary | Banks Island | 20.5817 |
| 34549 | Peary | Bathurst Island | 37.3995 |
| 34550 | Peary | Bathurst Island | 36.8197 |
| 34554 | Peary | Bathurst Island | 21.873 |
| 34555 | Peary | Bathurst Island | 22.9262 |
| 34616 | Peary | Boothia | 22.1979 |
| 34629 | Peary | Boothia | 21.4233 |
| 17510 | Peary | Ellesmere Island | 19.9114 |
| 56190 | Peary | Ellesmere Island | 25.7352 |
| 58747 | Peary | Ellesmere Island | 19.1947 |
| 56188 | Peary | Ellesmere Island | 19.8334 |
| 34579 | Peary | Prince of Wales Island | 21.1315 |
| 23552 | Peary | Queen Elizabeth Islands | 20.7723 |
| 34519 | Peary | Somerset Island | 18.4809 |

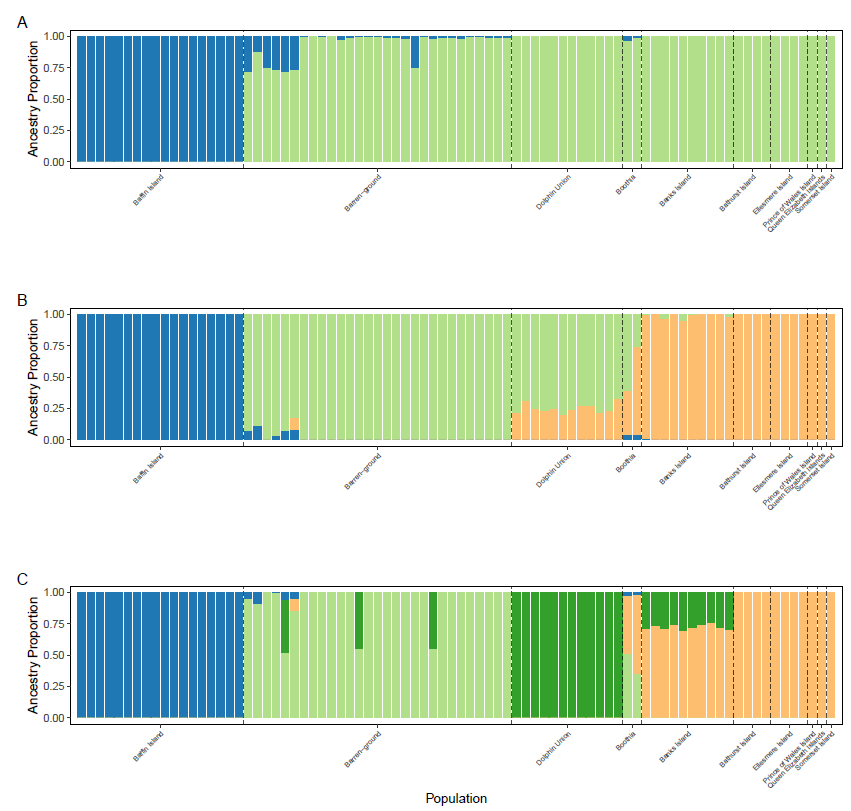

**FIGURE S1**. ADMIXTURE plots showing K2 (A) which separates Baffin Island, K3 (B) which separates Peary caribou with Boothia and Dolphin Union showing admixture with mainland barren-ground caribou, and K4 (C) which splits Dolphin Union caribou and shows Boothia and Banks Island Peary caribou as admixed.

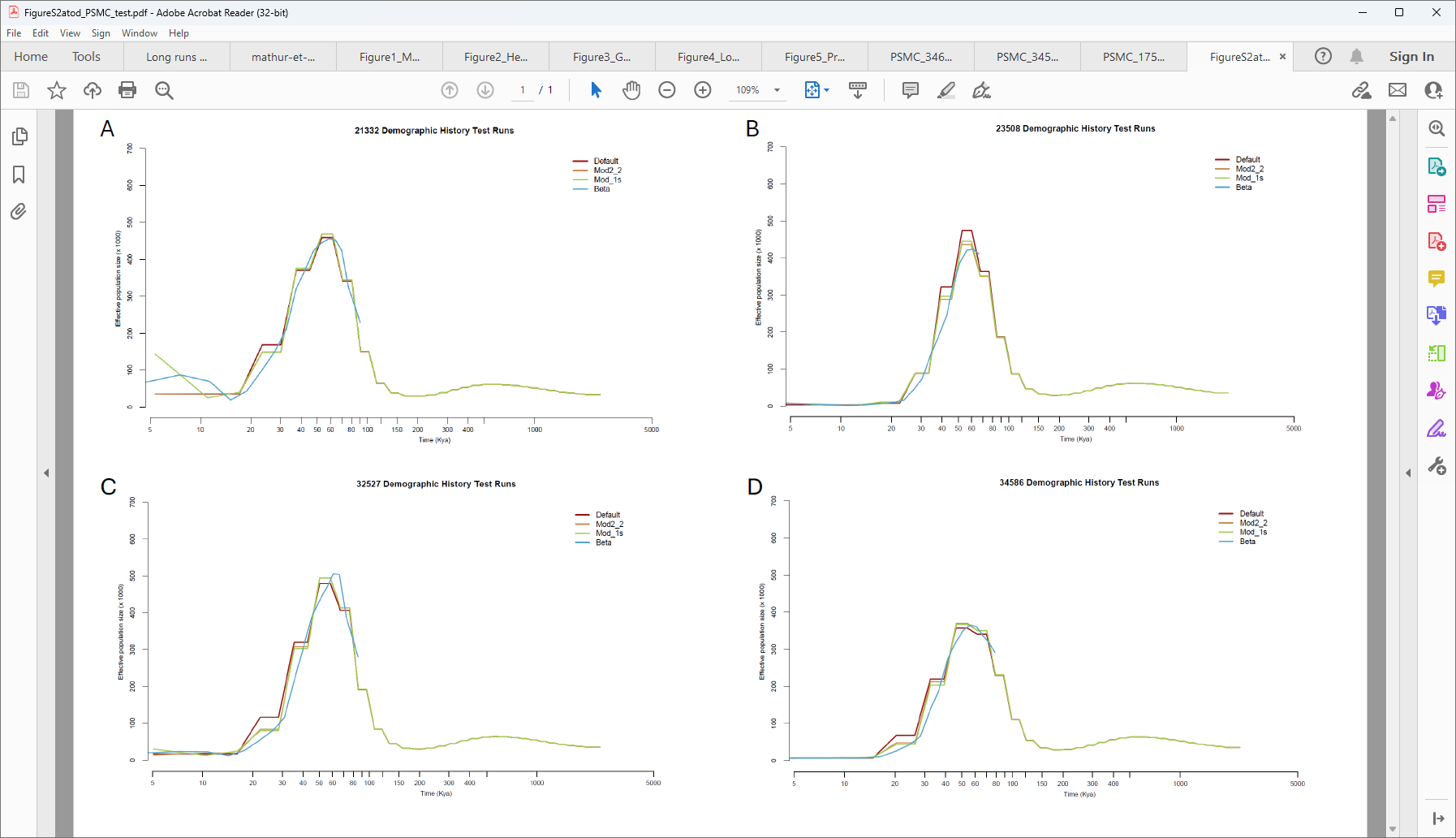

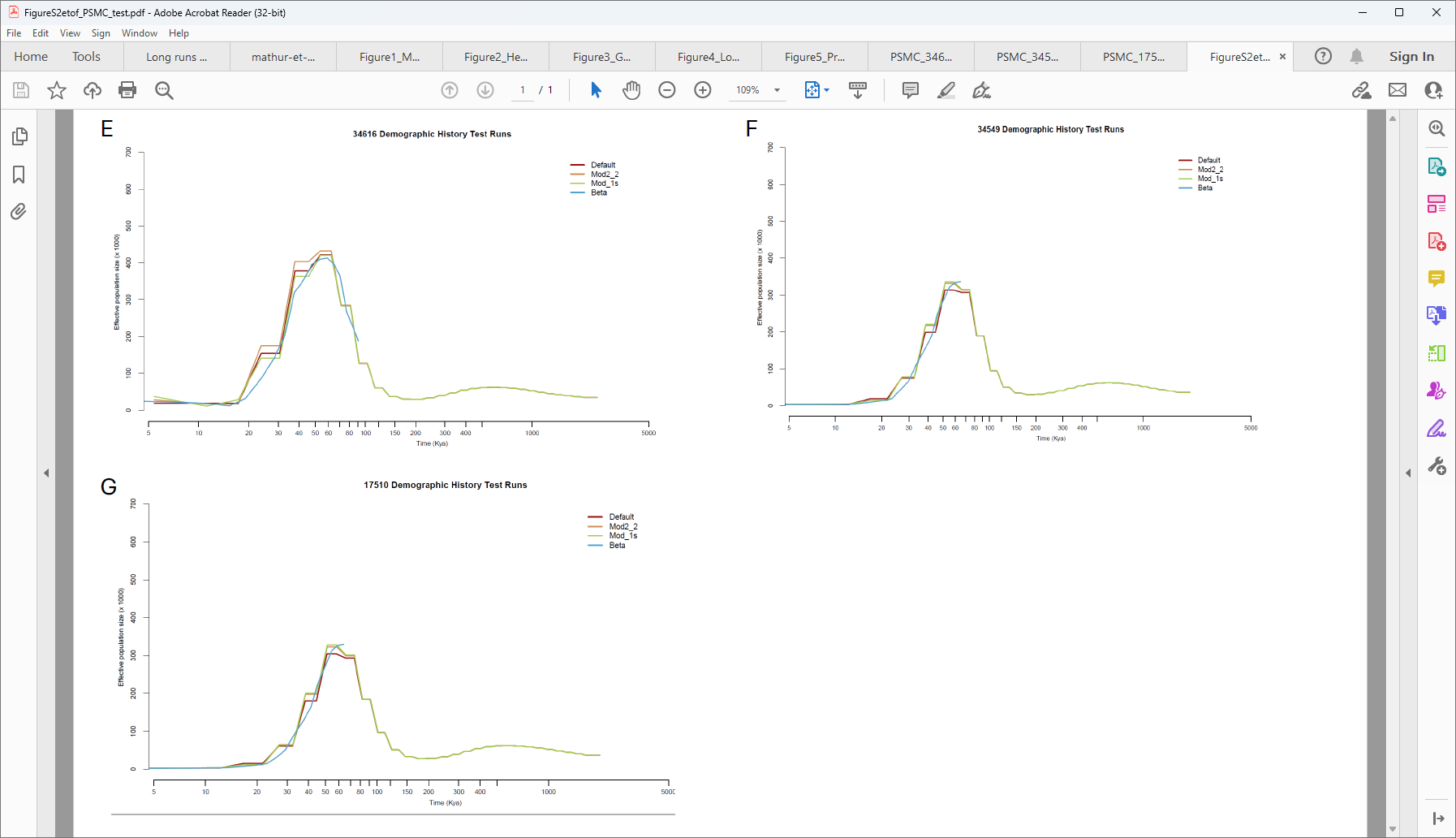

**FIGURE S2.** PSMC test runs to check the effect of parameters and Beta PSMC. Individuals include one mainland barren-ground (A), one Baffin Island (B), one Dolphin Union (C), one Banks Island (D), one Boothia (E), one Bathurst Peary (F), and one Ellesmere Peary (G) caribou.

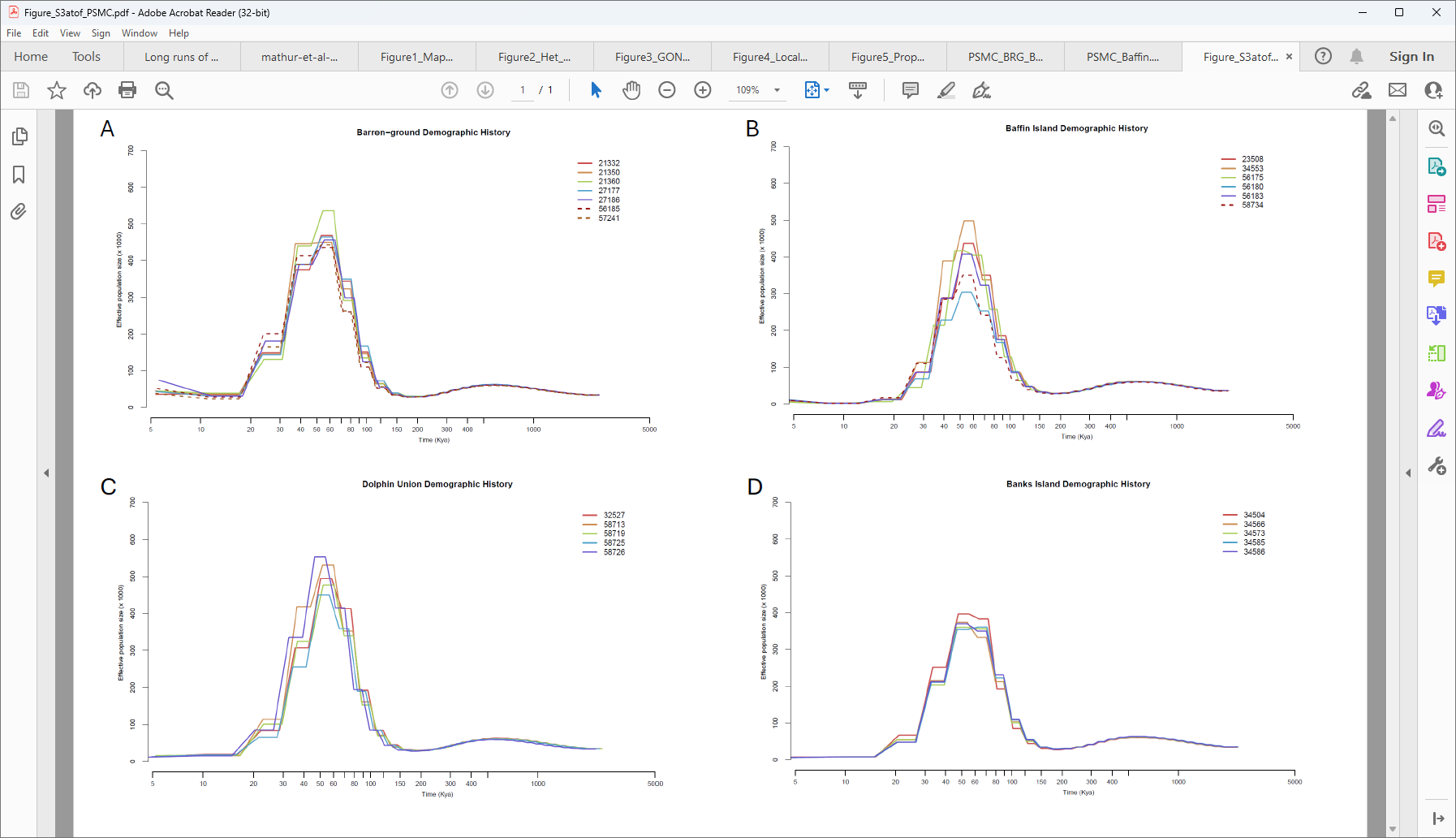

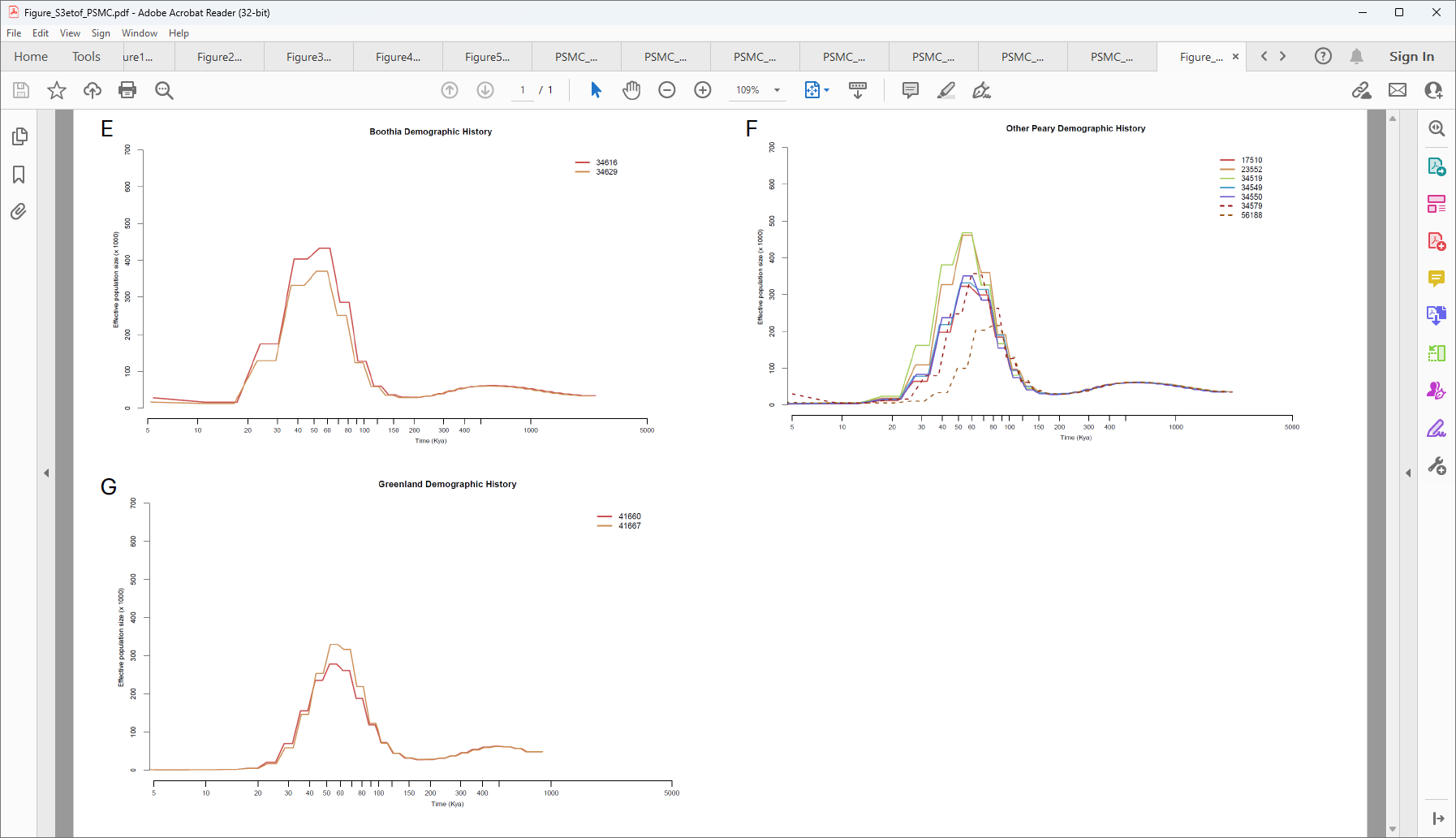

**FIGURE S3.** PSMC results mainland barren-ground (A), Baffin Island (B), Dolphin Union (C), Banks Island (D), Boothia (E), other Peary (F), and Greenland (G) caribou.

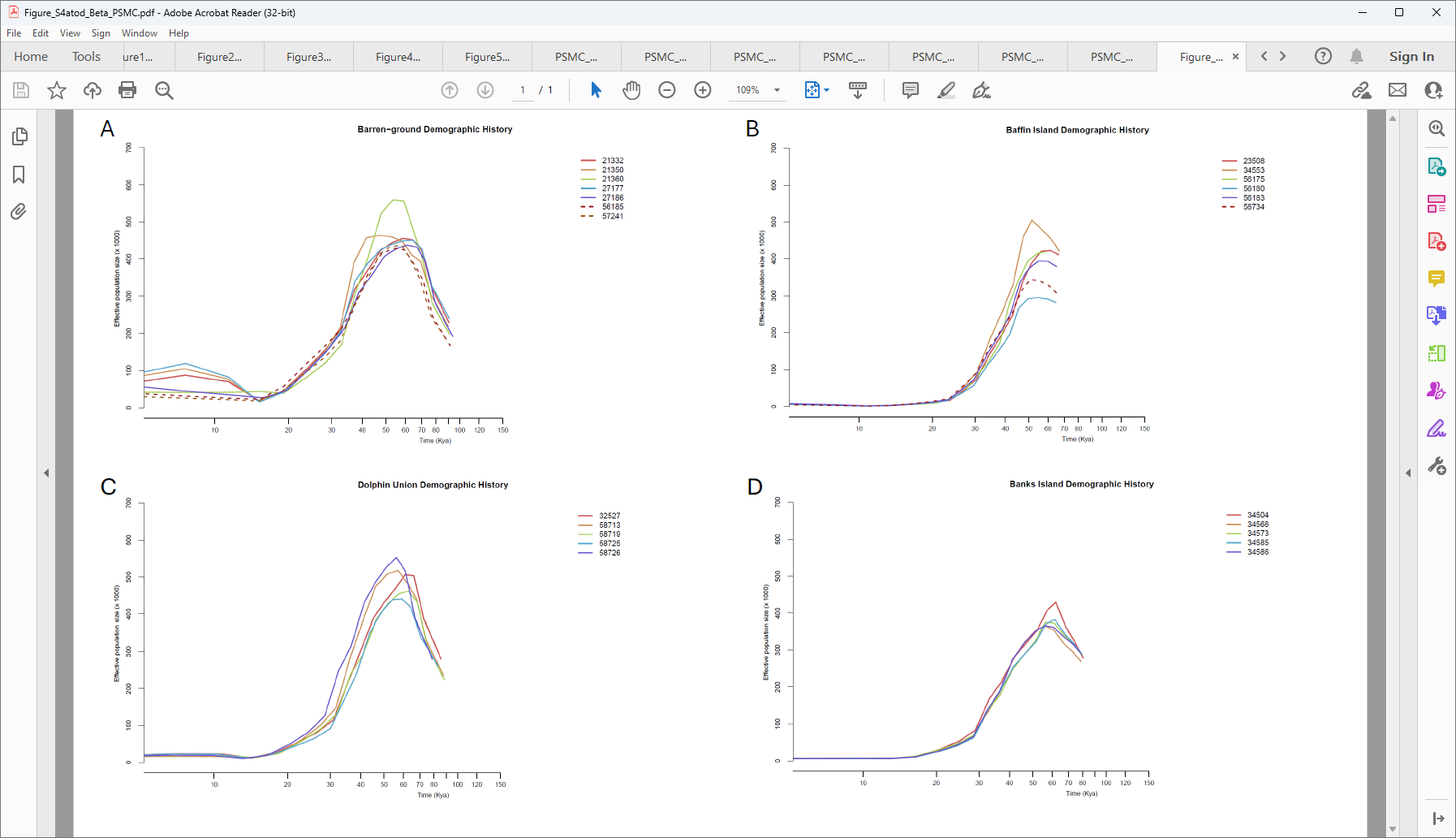

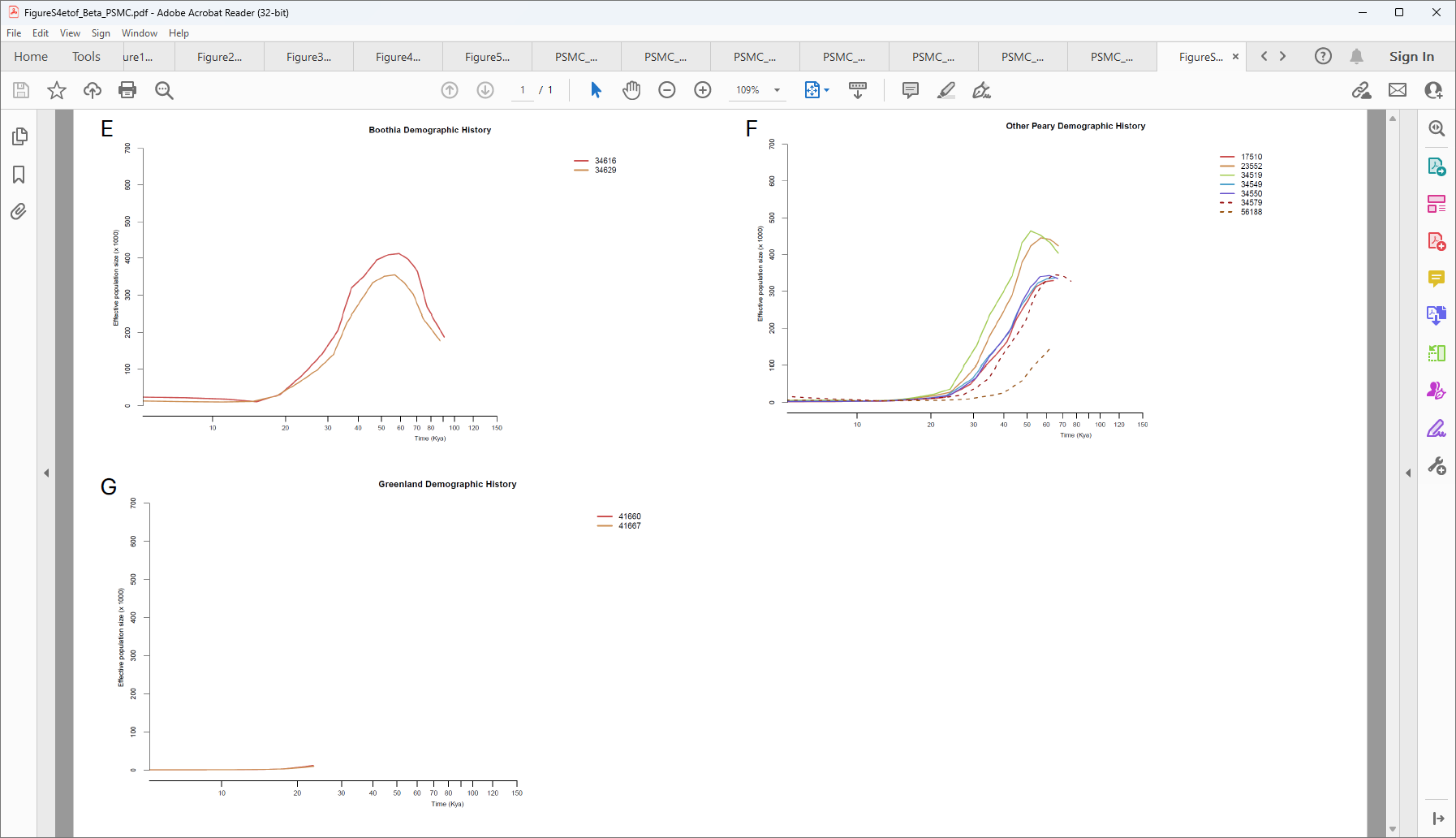

**FIGURE S4.** Beta PSMC results mainland barren-ground (A), Baffin Island (B), Dolphin Union (C), Banks Island (D), Boothia (E), other Peary (F), and Greenland (G) caribou.

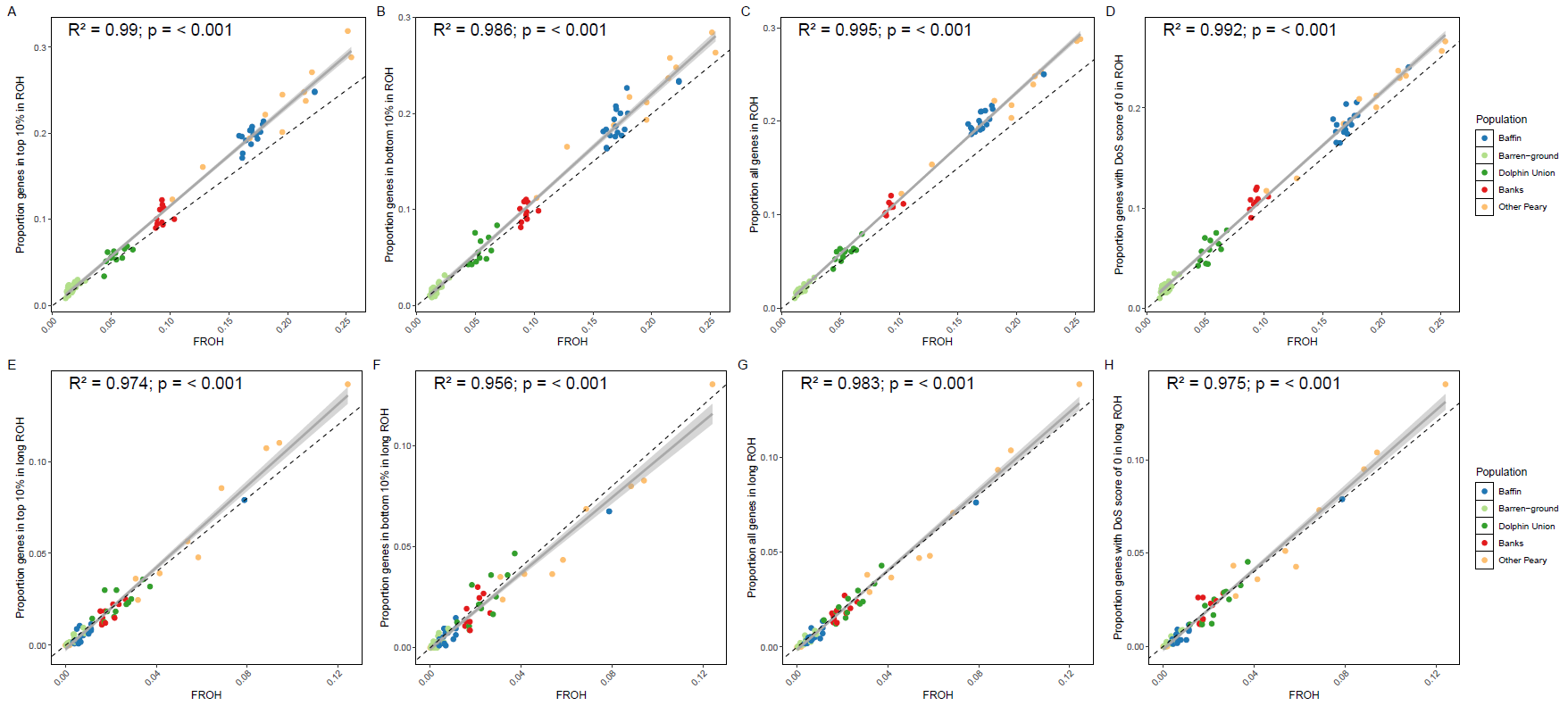

**FIGURE S5 |** Correlations of genome-wide F_ROH_ against F_ROH_ within the genes of different functional categories when calculating the DoS statistics. All ROH over 100KB are shown along the top (A to D) and only those over 1MB along the bottom (E to H), and with the variants within the top 10% (A and E), bottom 10% (B and F) of the DoS score distribution, as well as all variants used in the calculation (C and G), and those with a DoS score of zero (D and H).

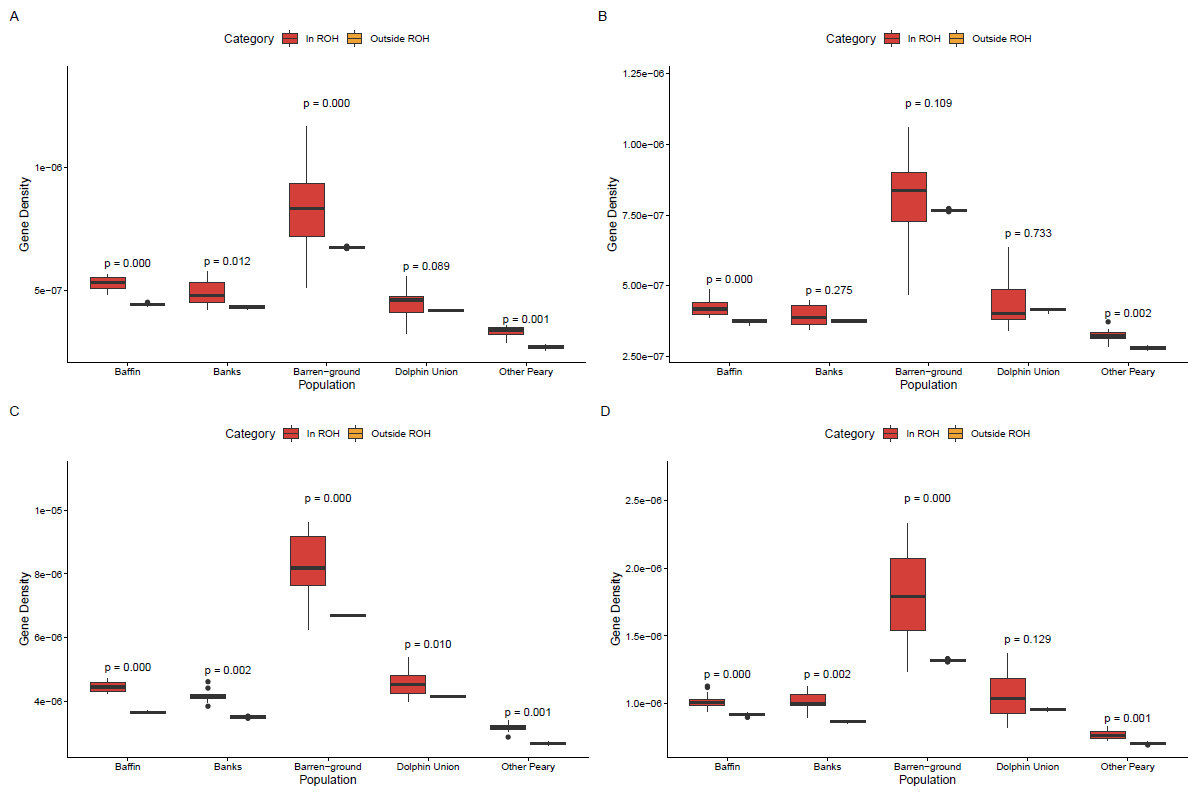

**FIGURE S6 |** The density of genes within vs outside ROH over 100KB showing the p value of a paired Wilcoxon signed-rank test for each population and for the genes within the top 10% (A), bottom 10% (B) of the DoS distribution, as well as all genes included in the calculation (C), and those with a score of 0 (D).

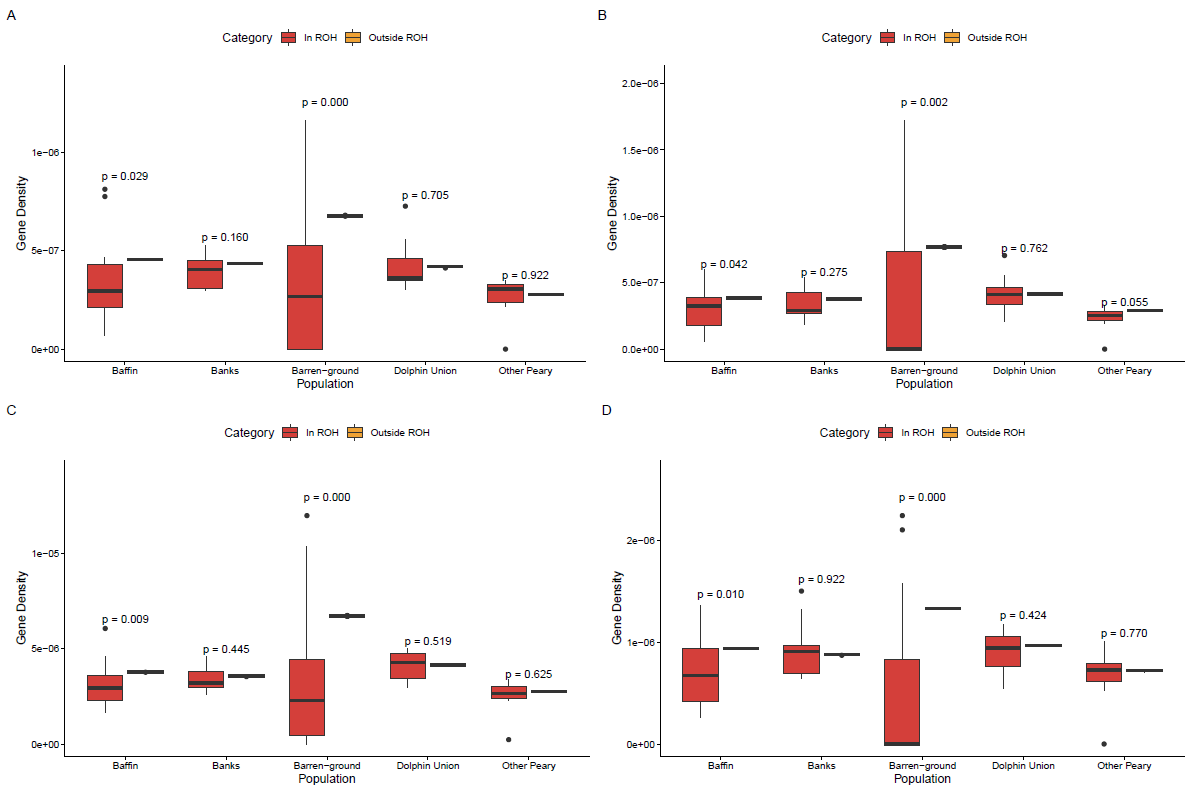

**FIGURE S7 |** The density of genes within vs outside ROH over 1MB showing the p value of a paired Wilcoxon signed-rank test for each population and for the genes within the top 10% (A), bottom 10% (B) of the DoS distribution, as well as all genes included in the calculation (C), and those with a score of 0 (D).
